# A conserved assembly switch controls SAMD9-family antiviral immunity

**DOI:** 10.64898/2026.12.10.772969

**Authors:** Chengzhi Yu, Chen Wang, Yongzhi Chen, Emily H. Sholi, Boyang Shi, Longteng Zhang, Vijayalalitha Ramanarayanan, Richard I. Gregory, Andrei A. Korostelev, Katherine A. Fitzgerald, Tian-Min Fu

## Abstract

Cell-autonomous antiviral immunity spans animals and bacteria, yet whether related defense proteins use shared activation mechanisms remains unexplored. Human SAMD9 is an interferon-induced restriction factor whose dysregulation causes developmental and hematological disorders, whereas bacterial SAMD9-like proteins mediate antiphage defense. Here we uncover a conserved assembly mechanism in which two interfaces control opposing functional states of SAMD9. Cryo-electron microscopy structures reveal an ATPase-mediated resting state and a distinct SIR2-mediated activation-associated state. SIR2-dependent association promotes dimerization and activation of the SAMD9 nuclease in bacterial and human proteins, whereas disrupting this interface compromises nuclease function. Activated SAMD9 selectively cleaves tRNAs within their anticodon loops, although bacterial and human proteins recognize distinct substrates, linking effector activation to translational restriction and antiviral defense. These findings establish a conserved assembly switch coupling SAMD9 activation to selective tRNA cleavage and reveal a shared regulatory strategy connecting mammalian antiviral restriction with bacterial antiphage immunity.

## INTRODUCTION

Higher-order assembly is a fundamental organizing principle of innate immune signaling across the tree of life^1–3^. Many immune receptors belong to the STAND (signal transduction ATPases with numerous domains) superfamily, in which a central ATPase couples nucleotide-dependent conformational changes to oligomerization and signaling^4–8^. In animals, Apaf-1 assembles into the disc-shaped apoptosome to activate caspase-9, whereas nucleotide-binding leucine-rich repeat receptors (NLRs) form inflammasomes that activate inflammatory caspases^5,9^. In plants, sensor NLRs assemble into pentameric resistosomes for immune defense^10,11^, whereas bacterial NLR-like proteins assemble into oligomers that mediate antiphage defense^12^. Despite their diverse architectures and functional outputs, these systems share a common principle in which ATPase-mediated oligomerization promotes activation.

Human SAMD9 and its paralog SAMD9L are interferon-induced antiviral restriction factors that constitute a major arm of cell-intrinsic immunity against poxviruses and an expanding spectrum of DNA and RNA viruses^13–17^. Their physiological importance is also underscored by germline gain-of-function mutations that cause severe developmental disorders, bone marrow failure, and myelodysplastic syndrome^18–21^. Structurally, SAMD9 proteins comprise an N-terminal sterile alpha motif (SAM), an ALBA nuclease, a SIR2-like domain, a central STAND ATPase, and C-terminal tetratricopeptide repeat (TPR) and oligonucleotide/oligosaccharide-binding (OB) domains^14^. This ATPase-centered architecture closely resembles that of NLR immune receptors, suggesting that assembly-dependent regulation may be a conserved feature of SAMD9 function.

The ALBA domain has emerged as the antiviral effector that selectively cleaves cellular tRNAs, resulting in translational repression and restriction of viral replication^22,23^. Additional studies have proposed that SAMD9 directly recognizes viral nucleic acids and modulates innate immune signaling^24^. However, how these activities are restrained in resting cells and activated during infection remains poorly understood. SAMD9-like proteins are also found in bacteria and retain a core architecture similar to that of human SAMD9^25^, raising the possibility that mammalian and bacterial proteins preserve common regulatory principles despite their adaptation to distinct cellular environments and pathogens. Whether SAMD9 assembly is conserved across these systems, and how assembly controls its antiviral nuclease, remain unknown.

Here, we define a conserved assembly mechanism that regulates SAMD9-family antiviral activity. Complementary cryo-electron microscopy structures of SAMD9-family proteins reveal an ATPase-mediated resting state and a structurally distinct SIR2-mediated activation-associated assembly. SIR2-dependent association promotes dimerization and activation of the SAMD9 nuclease, whereas disruption of this interface compromises nuclease function. Human and bacterial SAMD9 proteins selectively cleave cellular tRNAs within their anticodon loops, linking nuclease activation to antiviral and antiphage defense. Together, these findings support a model in which ATPase-mediated assembly restrains SAMD9 activity, whereas SIR2-mediated association licenses nuclease activation. This conserved assembly switch provides a mechanistic link between mammalian antiviral restriction and bacterial antiphage immunity.

## RESULTS

### SAMD9-like proteins mediate antiviral defense in mammals and bacteria

To place SAMD9 antiviral function in an evolutionary context, we analyzed the sequence relationships and domain architectures of SAMD9-like proteins across prokaryotic and eukaryotic genomes. SAMD9-like proteins are broadly distributed in bacteria and animals and retain a conserved core architecture comprising an ALBA nuclease, a SIR2-like domain, a central STAND ATPase, and C-terminal TPR repeats (Fig. 1a). In contrast, peripheral domains vary substantially across lineages: bacterial homologs often lack the N-terminal SAM and C-terminal OB domains present in vertebrate proteins and can contain additional domains such as kinase, CARD, or Pyrin modules (Fig. 1a). Thus, despite extensive diversification, bacterial and animal SAMD9 proteins preserve a common ALBA-SIR2-ATPase-TPR core, suggesting that this architecture underlies a shared regulatory and effector framework.

**Fig. 1.**
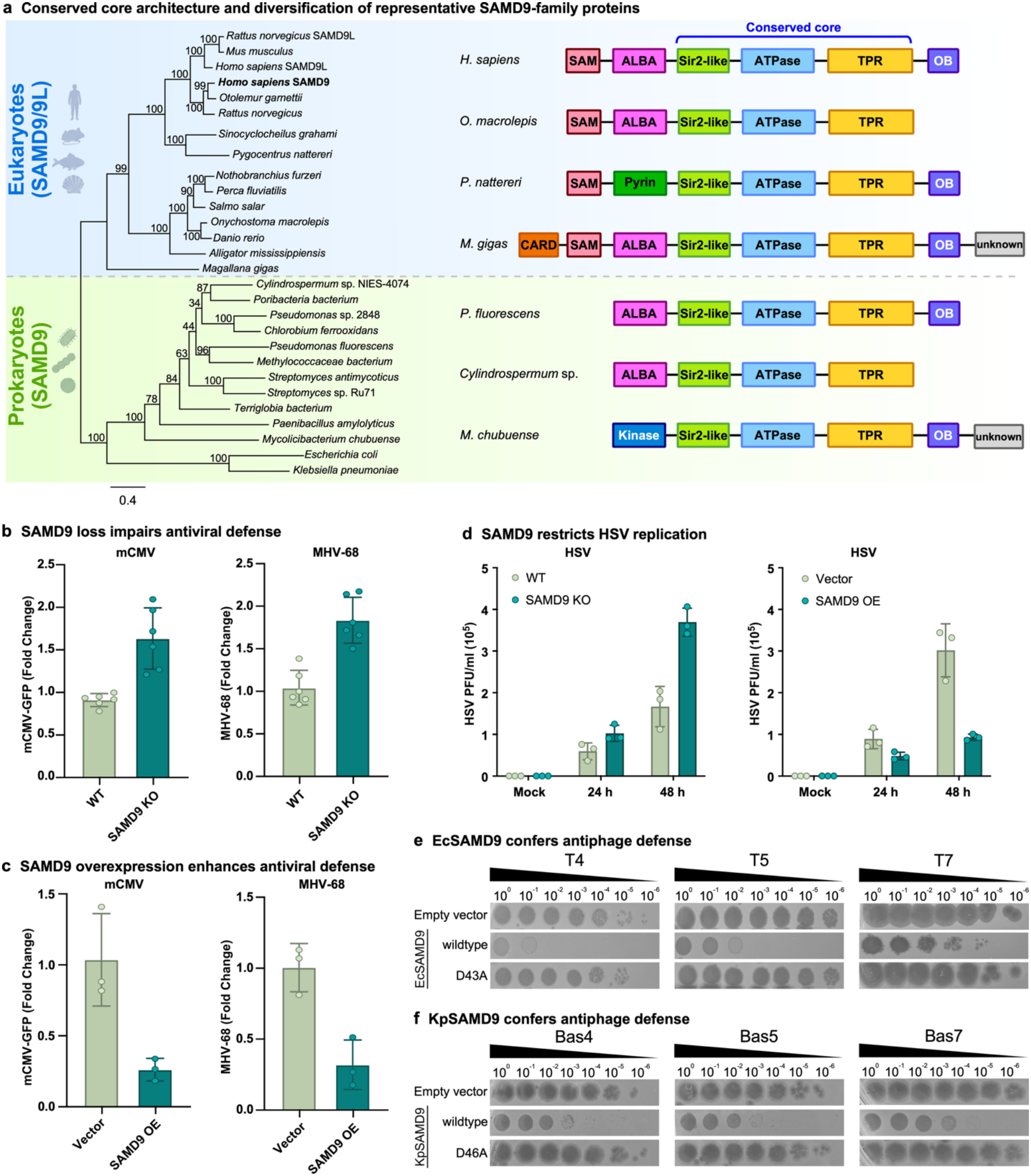
Conserved architecture and antiviral function of SAMD9-family proteins. **(a)** Representative bacterial and animal SAMD9-family proteins share a conserved ALBA-SIR2-STAND ATPase-TPR core, with lineage-specific variation in accessory domains, including SAM, Pyrin, CARD, kinase, and OB domains. SIR2, silent information regulator 2; STAND, signal transduction ATPases with numerous domains; TPR, tetratricopeptide repeat; SAM, sterile alpha motif; CARD, caspase activation and recruitment domain; OB, oligonucleotide/oligosaccharide-binding. **(b)** Loss of human SAMD9 impairs antiviral defense against DNA viruses. Relative replication of murine cytomegalovirus (mCMV) and murine gammaherpesvirus 68 (MHV-68) in wild-type (WT) and SAMD9 knockout (KO) cells, measured by reporter fluorescence. **(c)** Overexpression of SAMD9 enhances antiviral defense against mCMV and MHV-68. Viral replication was quantified by reporter fluorescence in vector control and SAMD9-overexpressing cells. **(d)** SAMD9 restricts herpes simplex virus 1 (HSV-1) replication. Viral titers (PFU ml⁻¹) following HSV-1 infection in WT and SAMD9 KO cells (left), and in control vector- or SAMD9-overexpressing (OE) cells (right), measured at the indicated time points. **(e)** *Ec*SAMD9 confers antiphage defense towards T4, T5, and T7 bacteriophages while the catalytic mutant *Ec*SAMD9(D43A) abolishes antiphage activity. **(f)** *Kp*SAMD9 confers antiphage defense towards Basel phages Bas4, Bas5, and Bas7 and the catalytic mutant *Kp*SAMD9(D46A) abolishes antiphage activity. Data in (B)-(D) are presented as mean ± SD from at least three biologically independent experiments (n ≥ 3). Plaque assays in (e) and (f) are representative of three independent experiments.

We first examined the antiviral activity of human SAMD9. Deletion of SAMD9 increased replication of multiple DNA viruses, including mCMV, MHV-68, and HSV, whereas SAMD9 overexpression enhanced antiviral restriction (Fig. 1b-1d). In contrast, SAMD9 had little or no detectable effect on the RNA virus examined under these conditions (Extended Data Fig. 1a). We next asked whether bacterial SAMD9-like proteins similarly function in antiviral defense. Heterologous expression of *E. coli* SAMD9 (EcSAMD9) conferred robust protection against bacteriophages T4, T5, and T7, whereas *K. pneumoniae* SAMD9 (KpSAMD9) protected against Bas4, Bas5, and Bas7 (Fig. 1e and 1f). These results establish bacterial SAMD9-like proteins as antiphage defense factors.

Because the ALBA nuclease is required for antiviral activity of human SAMD9, we asked whether the corresponding nuclease domain also mediates bacterial defense. Sequence and structural comparisons revealed conservation of putative catalytic residues within the bacterial ALBA domains (Extended Data Fig. 1b and 1c). Substitution of the conserved catalytic aspartate with alanine abolished the antiphage activities of both EcSAMD9 and KpSAMD9 (Fig. 1e and 1f), demonstrating that bacterial SAMD9 defense requires nuclease activity.

Together, these findings establish antiviral defense as a shared function of human and bacterial SAMD9 proteins and identify the conserved nuclease module as a common effector of this immunity. The preservation of both antiviral activity and core domain architecture across these divergent systems prompted us to investigate whether SAMD9 proteins also share a common mechanism of assembly and activation.

### Human SAMD9 adopts an ATPase-mediated resting assembly

To define the structural basis of human SAMD9 regulation, we screened multiple constructs and determined cryo-EM structures of a human SAMD9 construct lacking the flexible N-terminal SAM domain (ΔSAM), which yielded well-resolved particles for structural analysis (Extended Data Fig. 2a and 2b). Three-dimensional classification identified two predominant assemblies, a monomer and a symmetric dimer, reconstructed to 3.17 Å and 3.14 Å resolution, respectively (Extended Data Fig. 2b-2d and Extended Data Table 1).

The monomeric reconstruction reveals that SAMD9 is organized into two functionally distinct modules (Fig. 2a-2c). The N-terminal ALBA nuclease, which functions as the antiviral effector, was not resolved, indicating substantial conformational flexibility. In contrast, the C-terminal SIR2, ATPase, TPR, and OB domains form a compact regulatory module that was resolved at near-atomic resolution (Fig. 2a-2c, and Extended Data Fig. 2e-2i). The SIR2 domain adopts the conserved Rossmann-like fold characteristic of the SIR2 family but lacks the small subdomain required to form the canonical NAD+-binding pocket, suggesting that it has lost canonical NADase activity (Extended Data Fig. 2e-2f). Between the SIR2 and ATPase domains, we identified a previously unrecognized folded domain composed of an N-terminal β-hairpin followed by an α-β hairpin that form a compact triangular architecture (Extended data Fig. 2g). Because this domain physically bridges the SIR2 and ATPase domains, we designate it the SIR2-ATPase Bridging Domain (SABD). The ATPase adopts the canonical STAND architecture comprising the nucleotide-binding domain (NBD), HD1, winged-helix domain (WHD), and HD2 subdomains, and closely resembles the compact, closed conformations of inactive Apaf-1 and NLRC4 (Fig. 2d, and Extended Data Fig. 2j-2k). Unexpectedly, the nucleotide-binding pocket is occupied by ATP rather than ADP (Fig. 2d), indicating a regulatory mechanism distinct from that of canonical NLRs. C-terminal to the ATPase, seven tandem TPR motifs wrap around the ATPase and connect to a compact OB domain that adopts a five-stranded β-barrel fold (Extended data Fig. 2h-2i). Together, the SIR2, SABD, ATPase, TPR, and OB domains assemble into an integrated regulatory module that provides the structural framework for controlling SAMD9 activation.

**Fig. 2.**
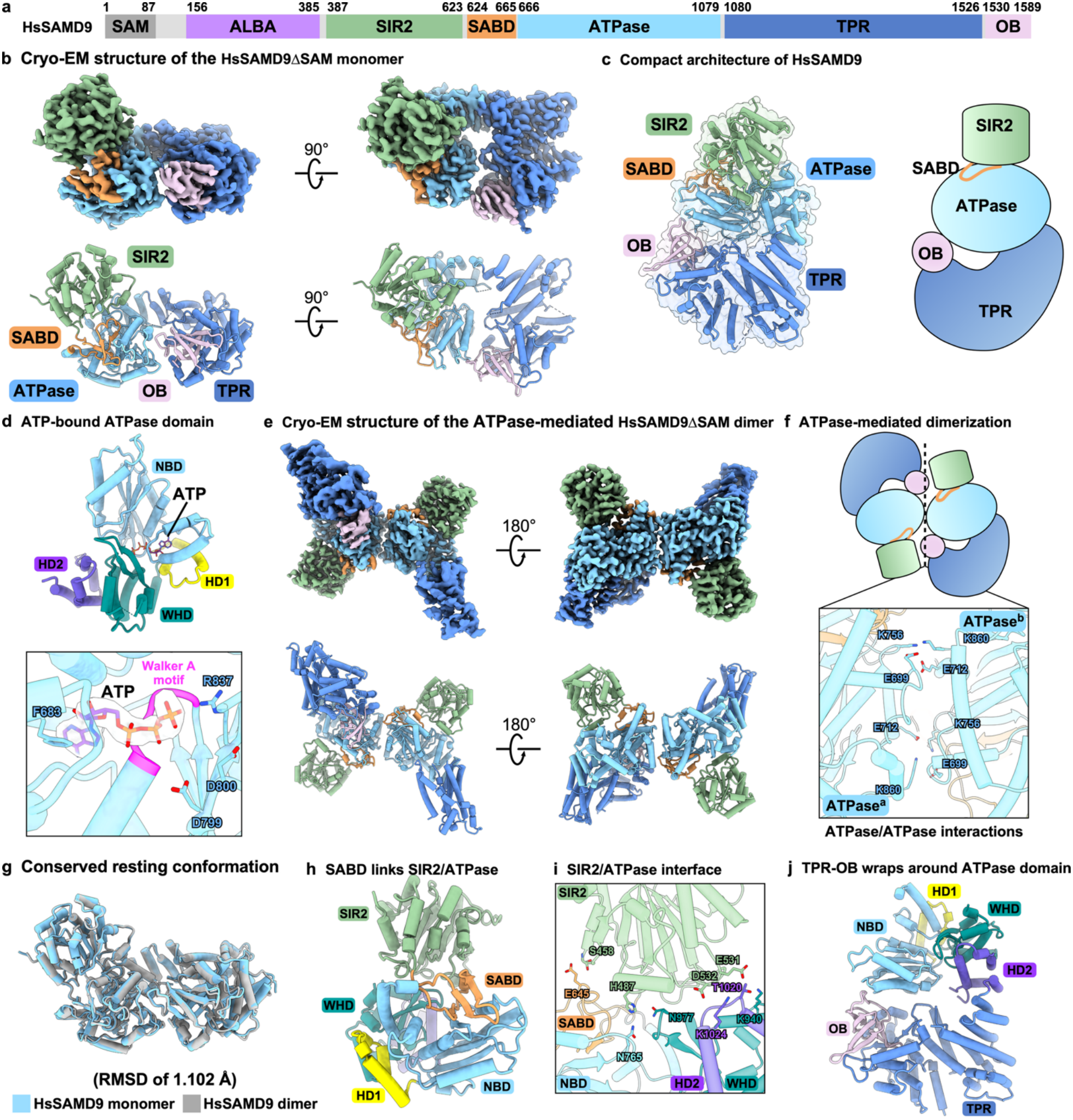
Human SAMD9 adopts an ATPase-mediated resting assembly. **(a)** Domain architecture of human SAMD9. The ΔSAM construct used for structural studies lacks the N-terminal SAM domain but retains the ALBA, SIR2, SIR2-ATPase Bridging Domain (SABD), ATPase, TPR, and OB domains. **(b)** Cryo-EM density map and atomic model of the HsSAMD9ΔSAM monomer shown in two orientations. Individual domains are color-coded as in (a). **(c)** Compact regulatory architecture of the HsSAMD9ΔSAM monomer. The atomic model and corresponding schematic illustrate the organization of the SIR2, SABD, ATPase, TPR, and OB domains. **(d)** Structure of the ATP-bound STAND ATPase domain. The nucleotide-binding domain (NBD), helical domains HD1 and HD2, and winged-helix domain (WHD) are indicated. Inset, close-up view of the nucleotide-binding pocket showing representative interactions coordinating ATP. **(e)** Cryo-EM density map and atomic model of the ATPase-mediated HsSAMD9ΔSAM dimer shown in two orientations. **(f)** ATPase-mediated dimerization of HsSAMD9. The two protomers associate through the ATPase domains; inset shows representative polar interactions at the ATPase-ATPase interface. **(g)** Structural superposition of monomeric and dimeric HsSAMD9ΔSAM reveals minimal conformational rearrangement upon ATPase-mediated dimerization (RMSD = 1.10 Å). **(h)** SABD bridges the SIR2 and ATPase domains within the compact regulatory module. **(i)** Close-up view of the SIR2-ATPase interface showing representative interactions that stabilize the regulatory core. **(j)** The TPR-OB module wraps around the ATPase domain to complete the compact regulatory architecture.

The dimer adopts a butterfly-shaped architecture in which two protomers associate exclusively through their ATPase domains while preserving the compact regulatory module observed in the monomer (Fig. 2e-2f). The ATPase domains adopt nearly identical conformations in both assemblies, closely resembling the inactive states of the STAND ATPases Apaf-1 and NLRC4^9,26^ (Fig. 2g and Extended Data Fig. 2j-2k). Although the N-terminal ALBA effector modules were not resolved because of conformational flexibility, their points of attachment indicate that they project from opposite sides of the ATPase dimer and are separated by more than 100 Å, making productive ALBA dimerization highly unlikely (Extended Data Fig. 2l). Because ALBA dimerization is essential for nuclease activation in Schlafen family proteins^27^, this arrangement is consistent with an autoinhibited state in which ATPase-mediated dimerization spatially restrains the effector domains.

To determine whether this assembly is maintained in the full-length protein, we next determined the cryo-EM structure of full-length human SAMD9 at 3.51 Å resolution (Extended Data Fig. 3a-3b, and Extended Data Table S1). The reconstruction exclusively resolved the ATPase-mediated dimer (Extended Data Fig. 3a). Similar to the ΔSAM construct, the complete C-terminal regulatory module was well resolved, whereas the N-terminal SAM and ALBA domains remained conformationally flexible (Extended Data Fig. 3c). The structural model of the ΔSAM dimer fitted seamlessly into the cryo-EM density of full-length SAMD9 with no detectable conformational rearrangements (Extended Data Fig. 3c). These findings suggest the ATPase-mediated dimer as the predominant resting-state assembly of human SAMD9.

Together, these structures therefore identify the ATPase-mediated dimer as a predominant resting assembly of human SAMD9, in which the nuclease domains are positioned in a configuration unfavorable for productive association.

### A compact regulatory network stabilizes the SAMD9 resting assembly

To understand how ATPase-mediated assembly maintains SAMD9 in a resting state, we examined the intra- and intermolecular interactions within the ATPase-mediated dimer. The two protomers associate exclusively through their ATPase domains, whereas an extensive intramolecular interaction network involving SIR2, the SIR2-ATPase Bridging Domain (SABD), ATPase, TPR, and OB domains stabilizes a compact regulatory scaffold (Fig. 2e). This architecture constrains the flexible nuclease modules in a configuration unfavorable for productive association.

The ATPase dimer interface buries approximately 740 Å² of solvent-accessible surface area and is stabilized predominantly by polar interactions, including charge-charge contacts between E699-K860 and E712-K756 (Fig. 2f). Notably, structural superposition of the monomeric and dimeric states reveals minimal conformational rearrangement upon ATPase-mediated dimerization (Fig. 2g). Thus, unlike canonical STAND proteins, in which ATPase oligomerization is coupled to large-scale conformational changes and activation, SAMD9 ATPase dimerization preserves the compact resting architecture.

Within each protomer, SABD forms a central structural bridge between the SIR2 and ATPase domains (Fig. 2h). Extensive contacts between SABD and the ATPase position the SIR2 domain above the WHD and HD2 subdomains, where additional SIR2-ATPase interactions reinforce the compact regulatory module (Fig. 2i). On the opposite face of the ATPase, the TPR and OB domains form a continuous arm that wraps around the ATPase core (Fig. 2j). A TPR loop contacts both the ATPase and SIR2 domains, while the C-terminal OB domain establishes additional contacts with the ATPase, further stabilizing this closed architecture (Extended Data Fig. 3d and 3e).

Together, the ATPase dimer interface, SABD bridge, and TPR-OB scaffold form an interconnected regulatory network that stabilizes the resting state of SAMD9. Rather than promoting further ATPase-driven oligomerization, activation therefore appears to require remodeling of this compact architecture.

### SIR2-mediated assembly remodels the SAMD9 architecture

Having established the ATPase-mediated autoinhibited assembly of human SAMD9, we next asked whether the regulatory architecture of SAMD9 is evolutionarily conserved. We therefore screened homologs from diverse bacterial species for biochemical and structural characterization. Among the proteins examined, one bacterial SAMD9 (hereafter referred to as bSAMD9) displayed superior biochemical behavior, yielding a stable and homogeneous protein suitable for cryo-EM analysis (Extended Data Fig. 4a-4b).

Cryo-EM analysis revealed a structurally distinct, asymmetric dimer mediated by the SIR2 domains (Fig. 3a-3c and Extended Data Fig. 4c-4d, and Extended Data Table 1). The two SIR2 domains associate in a shoulder-to-shoulder configuration, forming an extensive intermolecular interface (Fig. 3d). As in human SAMD9, the flexible ALBA domains were not resolved, whereas densities corresponding to SIR2, SABD, ATPase, TPR, and OB domains could be assigned (Fig. 3b-c). This mode of association is fundamentally different from the ATPase-mediated resting assembly of human SAMD9. Notably, overexpression of bSAMD9 was strongly toxic to *E. coli*, whereas mutation of its catalytic nuclease residue substantially reduced toxicity (Fig. 3e), consistent with spontaneous nuclease activation under these conditions. Together, these observations suggest that the SIR2-mediated dimer represents an active state of SAMD9.

**Fig. 3.**
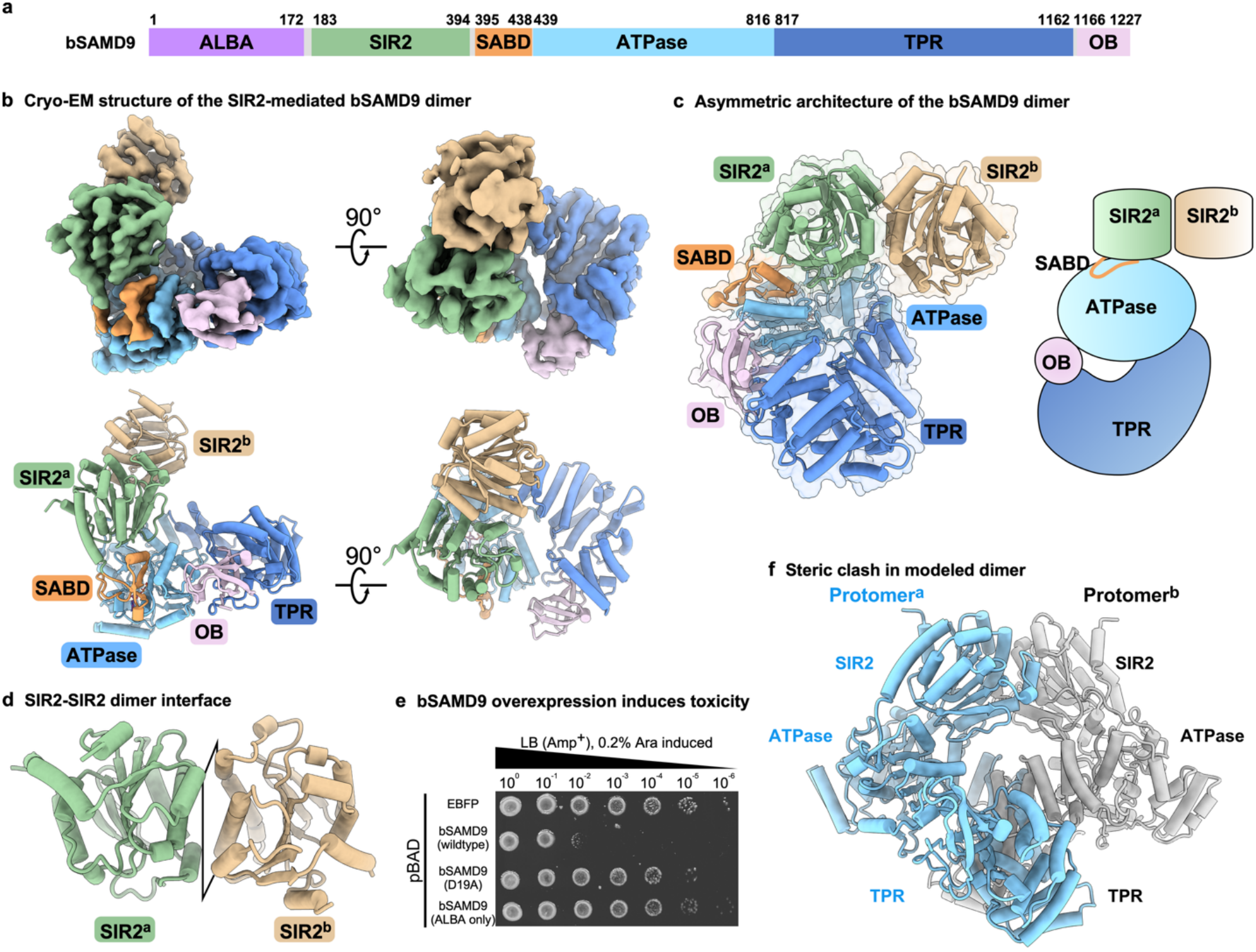
SIR2-mediated assembly remodels the SAMD9 regulatory architecture. **(a)** Domain architecture of Pseudomonas fluorescens SAMD9 (bSAMD9), comprising ALBA, SIR2, SABD, ATPase, TPR, and OB domains. **(b)** Cryo-EM density map and atomic model of the SIR2-mediated bSAMD9 dimer shown in two orientations. Domains are color-coded as in (a). **(c)** Asymmetric architecture of the bSAMD9 dimer. One protomer retains a largely intact regulatory core, whereas the second protomer is represented predominantly by the SIR2 domain. The corresponding schematic illustrates the asymmetric organization of the complex. **(d)** SIR2-SIR2 dimer interface showing the direct intermolecular association between the two SIR2 domains. **(e)** Cell viability assay following arabinose-induced expression of wild-type bSAMD9 and the indicated mutants or constructs in *E. coli*. **(f)** Modeling an intact regulatory core onto the SIR2-only protomer generates extensive steric clashes between the two regulatory modules.

A striking feature of the SIR2-mediated dimer is its pronounced conformational asymmetry. One protomer retains an essentially complete regulatory core, whereas the second is represented predominantly by the SIR2 domain, with little or no density for SABD, the ATPase, TPR, or OB domains (Fig. 3c). The well-resolved protomer closely resembles human SAMD9, with an overall RMSD of 5.9 Å (Extended Data Fig. 4e). In this protomer, SABD bridges the SIR2 and ATPase domains and positions SIR2 above the WHD and HD2 subdomains (Extended Data Fig. 4f). The ATPase remains ATP-bound and adopts a compact closed conformation (Extended Data Fig. 4g), while the TPR-OB region wraps around the ATPase to form the characteristic regulatory scaffold.

To understand the structural basis of this asymmetry, we modeled an intact regulatory core onto the SIR2-only protomer. The resulting model produced extensive steric clashes between the two regulatory modules, particularly within the ATPase-TPR region (Fig. 3f). Thus, two compact regulatory cores cannot be accommodated simultaneously within the SIR2-mediated dimer. Formation of this assembly therefore requires substantial remodeling of at least one protomer, consistent with the pronounced conformational heterogeneity observed by cryo-EM.

Together, these findings identify a structurally distinct SIR2-mediated SAMD9 assembly that is incompatible with the compact ATPase-mediated resting architecture. The transition between these alternative interfaces therefore provides a structural basis for remodeling SAMD9 from a restrained state toward an activation-associated assembly.

### SIR2-mediated association promotes SAMD9 nuclease activation

The SIR2 domains of bacterial SAMD9 form an extensive dimer interface, burying approximately 1,050 Å² of solvent-accessible surface area through an extensive network of hydrogen bonds and salt bridges (Fig. 4a). The close apposition of the two SIR2 domains within the asymmetric bSAMD9 dimer suggested that SIR2-mediated dimerization promotes productive association of the flexibly tethered ALBA effector domains. Consistent with this model, the isolated bacterial ALBA domain was monomeric, whereas addition of the SIR2 domain drove formation of a stable ALBA-SIR2 dimer (Extended Data Fig. 4h), indicating that SIR2 is sufficient to promote nuclease-domain association.

**Fig. 4.**
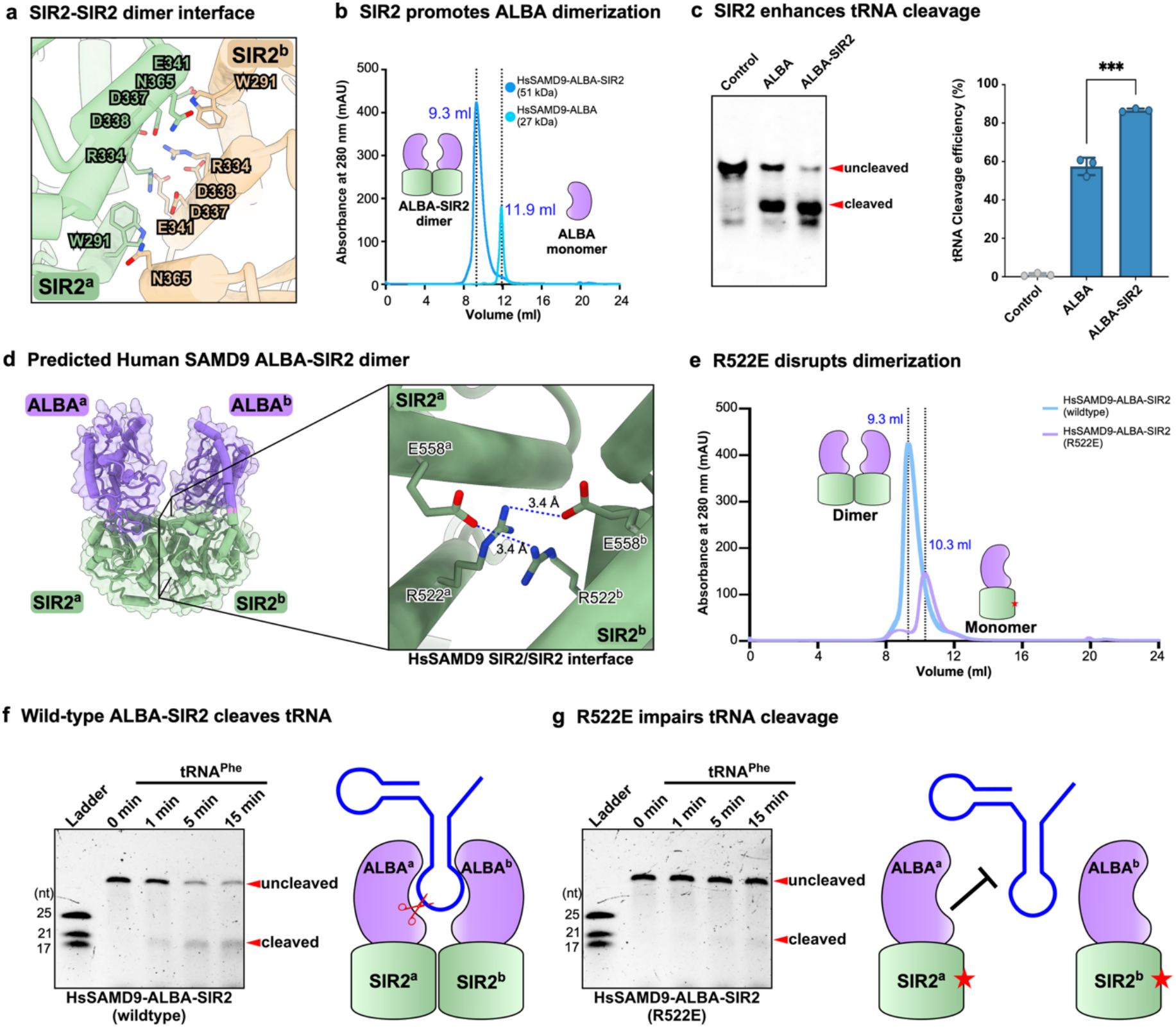
SIR2-mediated dimerization licenses ALBA nuclease activation. **(a)** SIR2-SIR2 dimer interface observed in the bacterial SAMD9 structure, highlighting representative hydrogen-bonding and electrostatic interactions between the two SIR2 domains. **(b)** Size-exclusion chromatography of human SAMD9 ALBA and ALBA-SIR2 constructs. The isolated ALBA domain is predominantly monomeric, whereas addition of the SIR2 domain promotes dimer formation. **(c)** In vitro tRNA cleavage assay comparing human SAMD9 ALBA and ALBA-SIR2 constructs using tRNA^Phe^ as substrate and quantification of tRNA cleavage. Data are presented as mean ± SD from three independent experiments. Statistical significance was assessed using a two-tailed unpaired Student’s t test; \*\*\**P* < 0.001. **(d)** AlphaFold3-predicted structure of the human SAMD9 ALBA-SIR2 dimer. The predicted SIR2-SIR2 interface contains reciprocal R522-E558 interactions. Predicted template modeling scores are indicated. **(e)** Size-exclusion chromatography of wild-type and R522E human SAMD9 ALBA-SIR2 constructs. The R522E substitution shifts the protein from a predominantly dimeric to a monomeric species. **(f)** Time-course analysis of tRNA^Phe^ cleavage by wild-type human SAMD9 ALBA-SIR2. **(g)** Time-course analysis of tRNA^Phe^ cleavage by the R522E ALBA-SIR2 mutant.

We next asked whether this mechanism is conserved in mammalian SAMD9. Similar to the bacterial protein, the isolated human ALBA domain remained monomeric, whereas the human SIR2-ALBA construct formed a stable dimer (Fig. 4b), indicating that SIR2-mediated ALBA dimerization has been evolutionarily conserved. Importantly, the human SIR2-ALBA dimer exhibited substantially greater nuclease activity toward tRNA^Phe^ than the isolated ALBA domain (Fig.4c), demonstrating that SIR2-mediated dimerization directly activates the ALBA nuclease.

To further test whether SIR2 dimerization is required for activation, we used AlphaFold3 to predict a SIR2-mediated human SAMD9 dimer, which positioned the two SIR2 domains in a symmetric interface containing reciprocal R522-E558 interactions^28^ (Fig. 4d and Extended Data Fig. 4i). Substitution of R522 with glutamate shifted the ALBA-SIR2 construct from a predominantly dimeric to a monomeric species by size-exclusion chromatography (Fig. 4e), indicating that this interface is important for dimer formation. Consistent with this assembly defect, the R522E mutant exhibited markedly reduced tRNA cleavage compared with wild-type ALBA-SIR2 (Fig. 4f and 4g), supporting a model in which SIR2-mediated dimerization licenses ALBA nuclease activity.

Together, these results identify the SIR2-like domain as a conserved regulatory assembly module that promotes SAMD9 nuclease dimerization and activation. Thus, SIR2-mediated association provides a direct mechanistic link between SAMD9 assembly and antiviral effector function.

### Bacterial SAMD9 selectively cleaves cellular tRNAs via its nuclease domain

Having established that SIR2-mediated assembly activates the ALBA nuclease, we next sought to define the downstream effector mechanism of bacterial SAMD9. Previous studies demonstrated that human SAMD9 restricts viral replication through ALBA-dependent cleavage of cellular tRNAs. We therefore asked whether bacterial SAMD9 employs a similar strategy. Using purified bSAMD9 and total *E. coli* tRNA as substrates, we found that wild-type bSAMD9 efficiently cleaved bacterial tRNAs, whereas mutation of the conserved catalytic residue within the ALBA nuclease active site abolished cleavage (Fig. 5a). Thus, bacterial SAMD9 functions as a nuclease-dependent tRNA endonuclease.

**Fig. 5.**
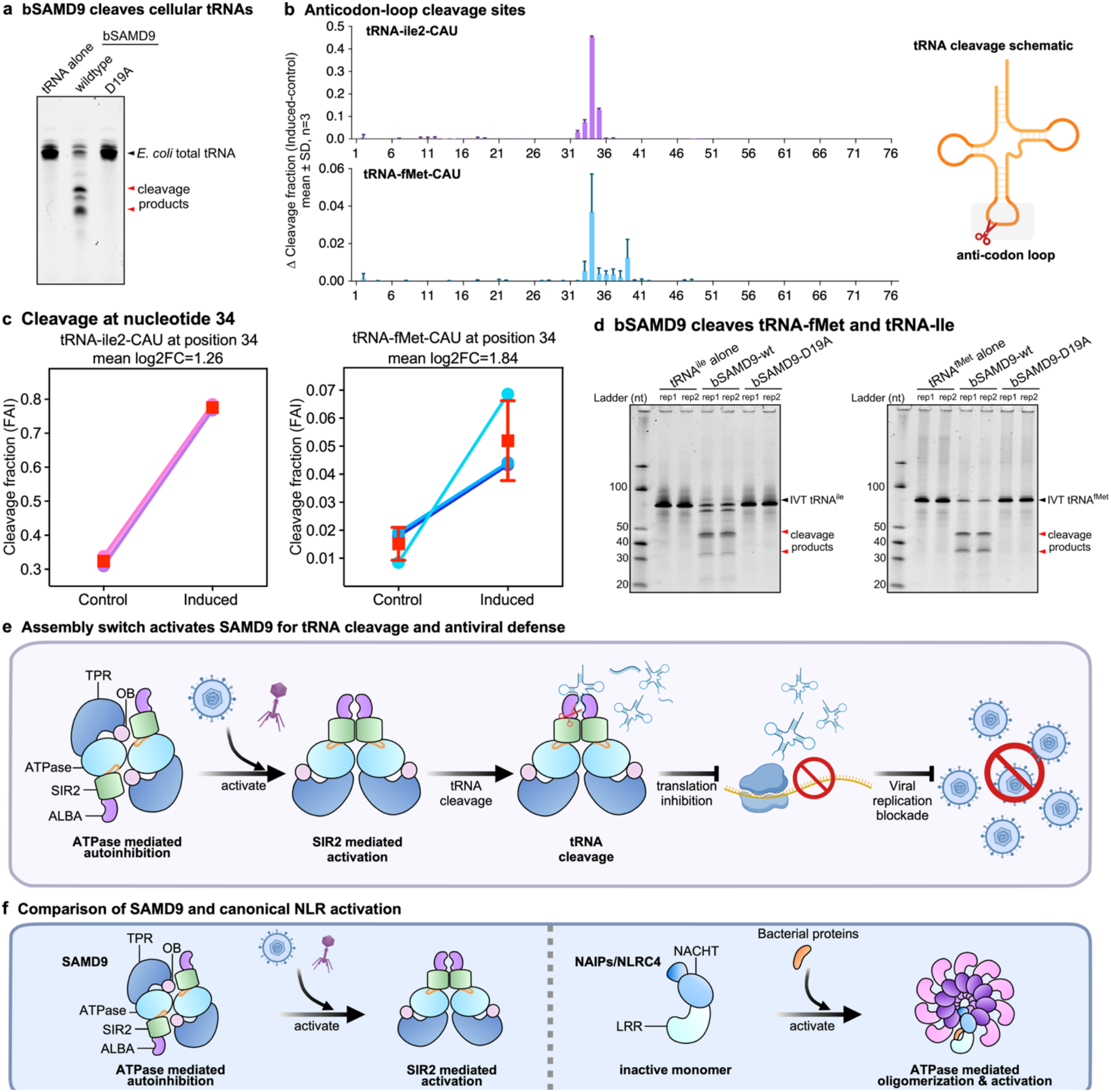
Conserved tRNA cleavage by SAMD9. **(a)** In vitro cleavage of E. coli total tRNA by wild-type bacterial SAMD9 (bSAMD9) and the catalytic mutant D19A. **(b)** Position-specific tRNA cleavage profiles of tRNA^Ile(CAU)^ and tRNA^fMet(CAU)^ following bSAMD9 induction. Changes in cleavage fraction relative to control are plotted across each mature tRNA. Data are mean ± SD from three biological replicates. Prominent cleavage peaks are detected at nucleotide 34 in both tRNAs. **(c)** Cleavage fractions at nucleotide 34 of tRNA^Ile(CAU)^ (left) and tRNA^fMet(CAU)^ (right) before and after bSAMD9 induction. Connected points represent matched biological replicates. **(d)** In vitro cleavage assays using tRNA^Ile(CAU)^ (left) and tRNA^fMet(CAU)^ (right) with wild-type bSAMD9 or D19A. Two independently prepared RNA samples are shown. **(e)** Model of the SAMD9 assembly switch. ATPase-mediated and SIR2-mediated assemblies, tRNA cleavage, translational inhibition, and viral replication blockade are illustrated. **(f)** Schematic comparison of SAMD9 and canonical NLR activation, highlighting ATPase-mediated autoinhibition and SIR2-mediated activation in SAMD9 versus ATPase-mediated oligomerization in NAIP-NLRC4.

To identify its preferred cellular substrates, we overexpressed wild-type bSAMD9 in *E. coli* and analyzed cellular tRNAs by high-throughput tRNA sequencing (Extended Data Fig. 5a). Comparative analysis identified tRNA^fMet(CAU)^ and tRNA^Ile(CAU)^ as the predominant substrates of bSAMD9 (Fig. 5b and Extended Data Fig. 5a). For both tRNAs, cleavage was strongly enriched at nucleotide 34 within the anticodon loop following bSAMD9 expression (Fig. 5b-5c and Extended Data Fig. 5b), revealing striking positional specificity for the decoding region of these substrates.

To validate these substrates biochemically, we generated tRNA^fMet(CAU)^ and tRNA^Ile(CAU)^ by *in vitro* transcription and tested them directly with purified bSAMD9. Wild-type bSAMD9 efficiently cleaved both tRNAs into the expected products, whereas the catalytic mutant was inactive (Fig. 5d), confirming that tRNA^fMet(CAU)^ and tRNA^Ile(CAU)^ are direct substrates of bacterial SAMD9.

Collectively, these findings establish bacterial SAMD9 as a selective tRNA endonuclease that targets anticodon loops of specific cellular tRNAs. Together with the structural and biochemical data, these results provide a mechanism by which SAMD9 activation can disrupt translation during antiphage defense. Although bacterial and mammalian proteins recognize distinct tRNA substrates, regulated nuclease activation emerges as a shared feature of SAMD9 antiviral immunity

## DISCUSSION

### A conserved antiviral strategy across bacteria and mammals

Our study reveals a shared regulatory strategy underlying SAMD9-mediated antiviral defense in bacterial and mammalian systems. Despite substantial evolutionary divergence, SAMD9-family proteins retain a conserved nuclease-SIR2-STAND ATPase-TPR core and use regulated nuclease activity for antiviral defense. Human SAMD9 restricts viral replication, whereas bacterial SAMD9-like proteins confer antiphage protection.

Both systems converge on selective cleavage of cellular tRNAs. Bacterial SAMD9 targets initiator methionine and isoleucine tRNAs at their anticodon loops, whereas human SAMD9 preferentially cleaves phenylalanine tRNA. Thus, distinct substrate preferences converge on anticodon-loop cleavage that restricts translation and creates an unfavorable environment for viral or phage replication. These differences likely reflect adaptation to distinct cellular and pathogen contexts.

Our structural and biochemical analyses further identify SIR2-dependent nuclease assembly as a shared activation mechanism. SIR2-mediated association promotes nuclease dimerization and activity in both bacterial and human SAMD9, providing a mechanistic link between mammalian cell-autonomous antiviral restriction and bacterial antiphage immunity (Fig. 5e).

### An assembly switch controls SAMD9 activation

The complementary SAMD9 structures reveal two distinct assembly modes that support an assembly-switch model for nuclease activation (Fig. 5e). ATPase-mediated dimerization preserves a compact resting architecture that spatially separates the flexible nuclease domains. In contrast, SIR2-mediated association forms a distinct interface that requires remodeling of the regulatory core and promotes productive nuclease assembly. Together with the biochemical effects of SIR2-dependent dimerization, these observations support a model in which SAMD9 transitions from an ATPase-mediated restrained state toward a SIR2-mediated activation-associated assembly.

This mechanism differs from canonical STAND signaling, in which ATPase-dependent oligomerization drives formation of active complexes, including apoptosomes, inflammasomes, resistosomes, and bacterial NLR assemblies (Fig. 5f). In SAMD9, ATPase-mediated assembly instead maintains the resting state, whereas a second interface mediated by SIR2 promotes effector activation. Separation of these two functions may provide stringent control over a potentially harmful tRNA nuclease, preventing inappropriate activation while allowing rapid antiviral responses.

### A SIR2-like domain repurposed as an assembly module

The SIR2-like domain illustrates how an ancestral enzyme fold can be repurposed for immune regulation. Whereas canonical SIR2 enzymes form an NAD-binding catalytic pocket, the SAMD9 SIR2-like domain lacks key elements of this architecture, suggesting a predominantly regulatory role. Consistently, SIR2 participates in distinct interaction networks in the two SAMD9 states. In the resting architecture, it is integrated into the compact regulatory core through the SABD and ATPase. In the activation-associated assembly, SIR2 forms an intermolecular interface that promotes nuclease dimerization. The dimerization of SIR2 drives nuclease-domain association in both bacterial and human SAMD9, enhances nuclease activity, and disruption of the SIR2 interface compromises both assembly and function. Thus, the SIR2-like domain acts as a regulatory assembly module that couples SAMD9 dimerization to effector activation. By combining ATPase-mediated autoinhibition with SIR2-dependent activation, SAMD9 reveals an alternative regulatory strategy for STAND-family antiviral proteins.

## Data and code availability

- Accession numbers for the human SAMD9 monomer, dimer, full-length SAMD9, and bacterial SAMD9, are as follows: (coordinates of atomic models: 36GX, 36GW, and 35UO deposited to Protein Data Bank), and (density map: EMD-77559, EMD-77558, EMD-78060, and EMD-77194 deposited to Electron Microscopy Data Bank). These datasets are publicly available as of the date of publication.
- The tRNA-sequencing raw data generated in this study have been deposited in the NCBI Sequence Read Archive (SRA) under BioProject accession number PRJNA1483725 and will be publicly available as of the date of publication
- This paper does not report original code.
- Any additional information required to reanalyze the data reported in this paper is available from the lead contact upon request.

## ACKNOWLEDGMENTS

We thank Drs. Chen Xu, Christna Ouch, and Jeng-Yih Chang at the UMass Chan Medical School Cryo-EM center for grid screening and data collection, and Drs. Tara Fox, Thomas Edwards, and Adam Wier at the National Cancer Institute’s National Cryo-EM Facility for data collection. This research was, in part, supported by the National Cancer Institute’s National Cryo-EM Facility at the Frederick National Laboratory for Cancer Research under contract 75N91019D00024. T.M.F. is supported by National Institutes of Health grant R35 GM147465-04 and National Science Foundation (NSF) Career Award 2443689. C.Y. is supported by Cancer Research Institute postdoctoral fellowship CRI17713.

## AUTHOR CONTRIBUTIONS

T.M.F. conceived the project. C.W, and T.M.F. performed molecular cloning, biochemical purification, and structure determination of human SAMD9. C.Y. performed cloning, biochemical analysis, and structural determination of bacterial SAMD9. C.Y. and C.W. performed structure-guided mutagenesis, tRNA cleavage assays, and phage-plaque assay. Y.C. performed antiviral functional analysis of human SAMD9 with the supervision of K.A.F. B.S. and L.Z. performed tRNA sequencing with the supervision of R.I.G. V.R. and E.H.S. performed in vitro tRNA transcription and cleavage assay with the supervision of A.A.K. C.Y., C.W. and T.M.F. wrote the manuscript with input from all the authors.

---

**Extended Data Table 1.**
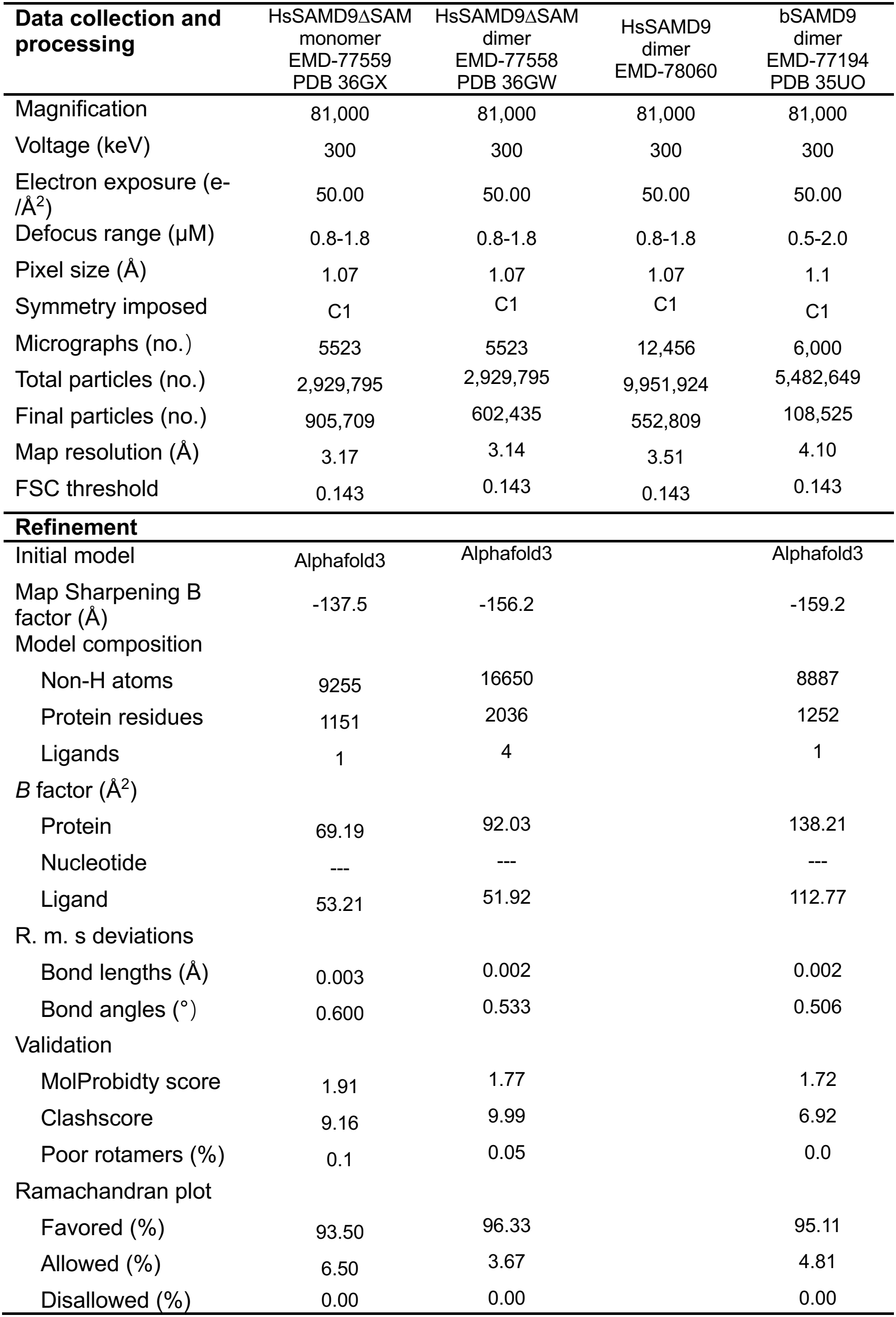
Cryo-EM data collection, refinement, and validation statistics.

