## Supplemental figures for "A conserved assembly switch controls SAMD9-family antiviral immunity"

*Correspondence: Kate.Fitzgerald@UMassmed.edu; Tianmin.Fu@UMassmed.edu.

### Supplemental Figures.

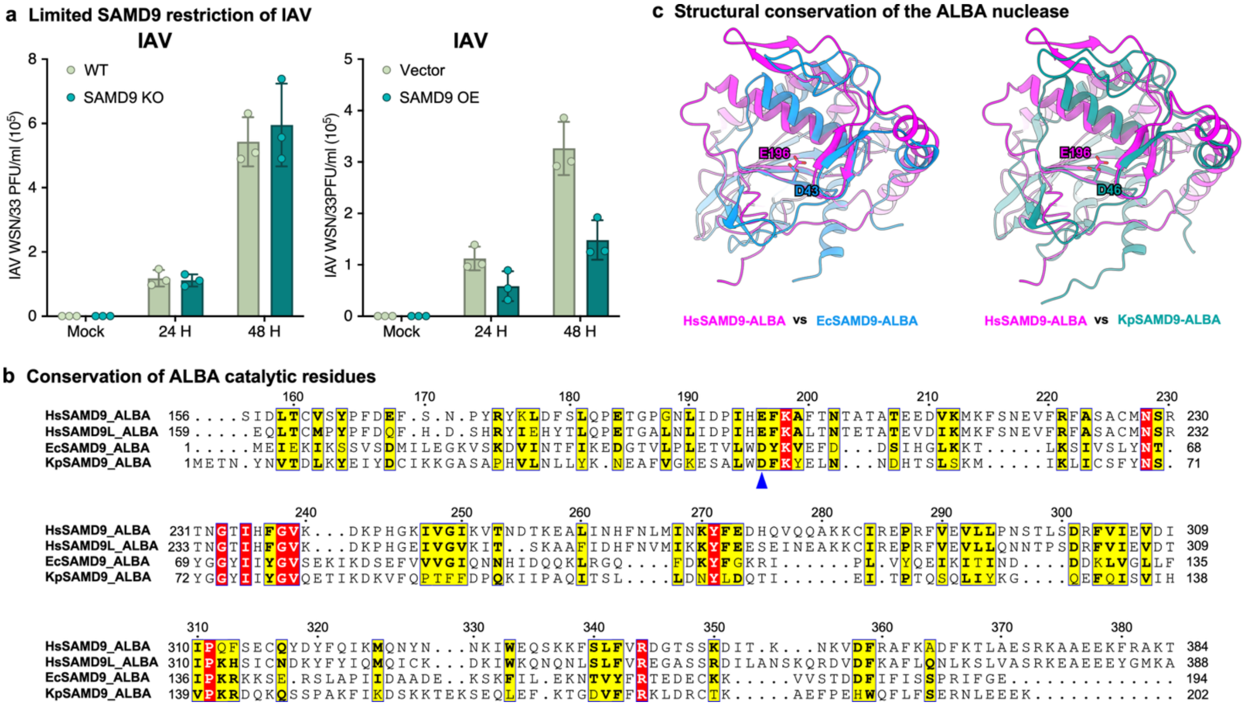



**Extended Data Fig. 1 Conserved active site of ALBA domain in SAMD9.**

**(a)** Influenza A virus (IAV; WSN33) replication in wild-type (WT) and SAMD9 knockout (KO) cells (left), and in vector control and SAMD9-overexpressing (OE) cells (right), measured by plaque assay at the indicated time points after infection.

**(b)** Multiple sequence alignment of the ALBA domains from human SAMD9, human SAMD9L, *Escherichia coli* SAMD9 (EcSAMD9), and *Klebsiella pneumoniae* SAMD9 (KpSAMD9). Conserved putative catalytic residues are highlighted.

**(c)** Structural superposition of the ALBA domains from HsSAMD9 and EcSAMD9 (left), and from HsSAMD9 and KpSAMD9 (right). Conserved active-site residues are shown as sticks, revealing preservation of the putative catalytic pocket across bacterial and mammalian homologs.

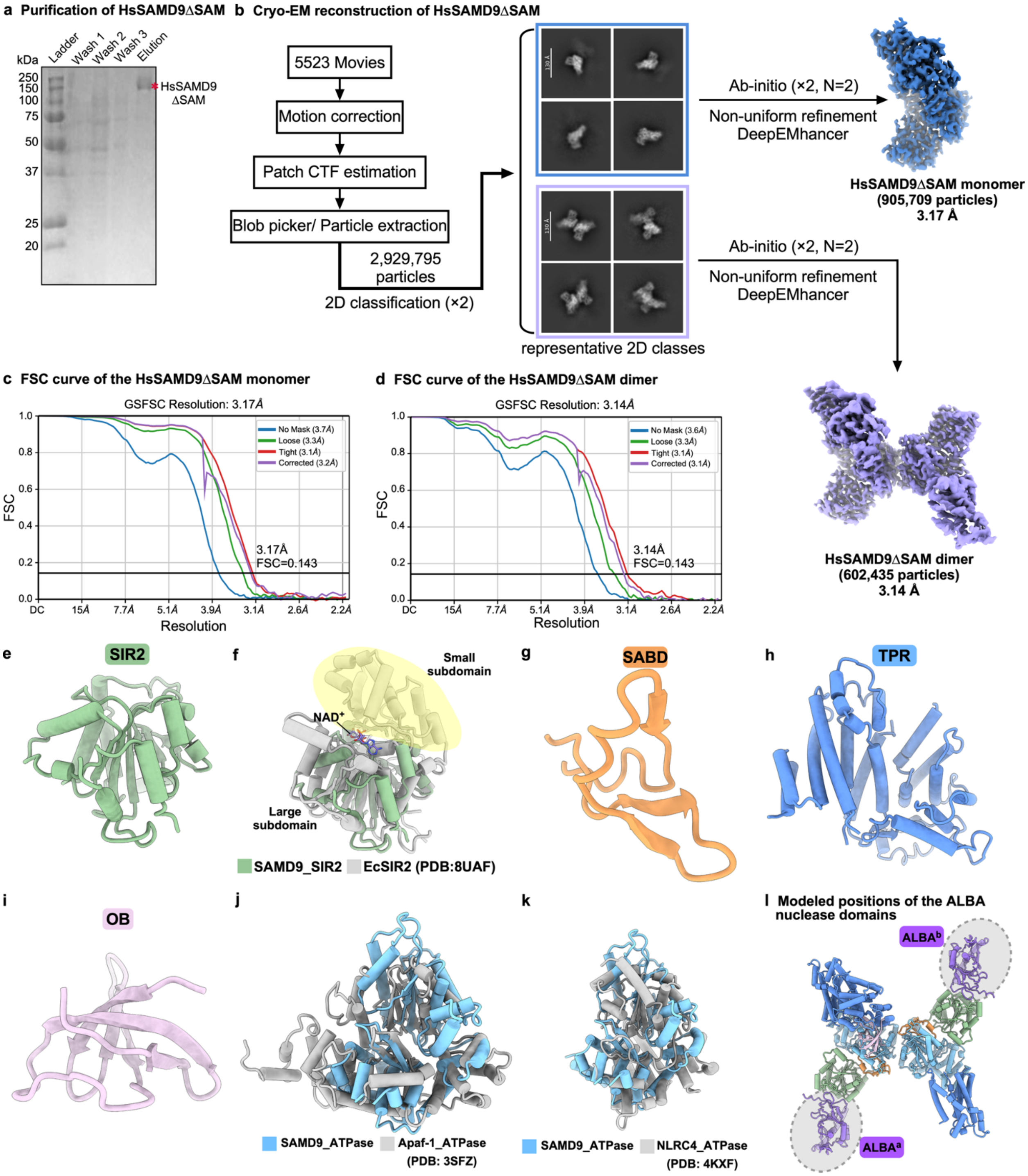


**Extended Data Fig. 2 Cryo-EM structure determination and structural features of HsSAMD9ΔSAM.**

**(a)** SDS-PAGE analysis of purified HsSAMD9ΔSAM used for cryo-EM studies.

**(b)** Cryo-EM data processing workflow for HsSAMD9ΔSAM. Representative 2D class averages and the final cryo-EM reconstructions of the monomer and ATPase-mediated dimer are shown.

**(c, d)** Gold-standard Fourier shell correlation (FSC) curves for the HsSAMD9ΔSAM monomer (C) and dimer (D), yielding overall resolutions of 3.17 Å and 3.14 Å, respectively.

**(e)** Ribbon representation of the HsSAMD9 SIR2 domain.

**(f)** Structural comparison of the HsSAMD9 SIR2 domain with the canonical SIR2 protein EcSIR2 (PDB: 8UAF).

**(g-i)** Ribbon representations of the SIR2–ATPase Bridging Domain (SABD) (G), TPR domain (H), and C-terminal OB domain (I).

**(j, k)** Structural superposition of the HsSAMD9 ATPase domain with the autoinhibited ATPase domains of Apaf-1 (PDB: 3SFZ) (J) and NLRC4 (PDB: 4KXF) (K).

**(l)** Model illustrating the predicted positions of the flexible ALBA domains in the ATPase-mediated dimer. The modeled two ALBA domains are positioned on opposite sides of the ATPase-mediated dimer.

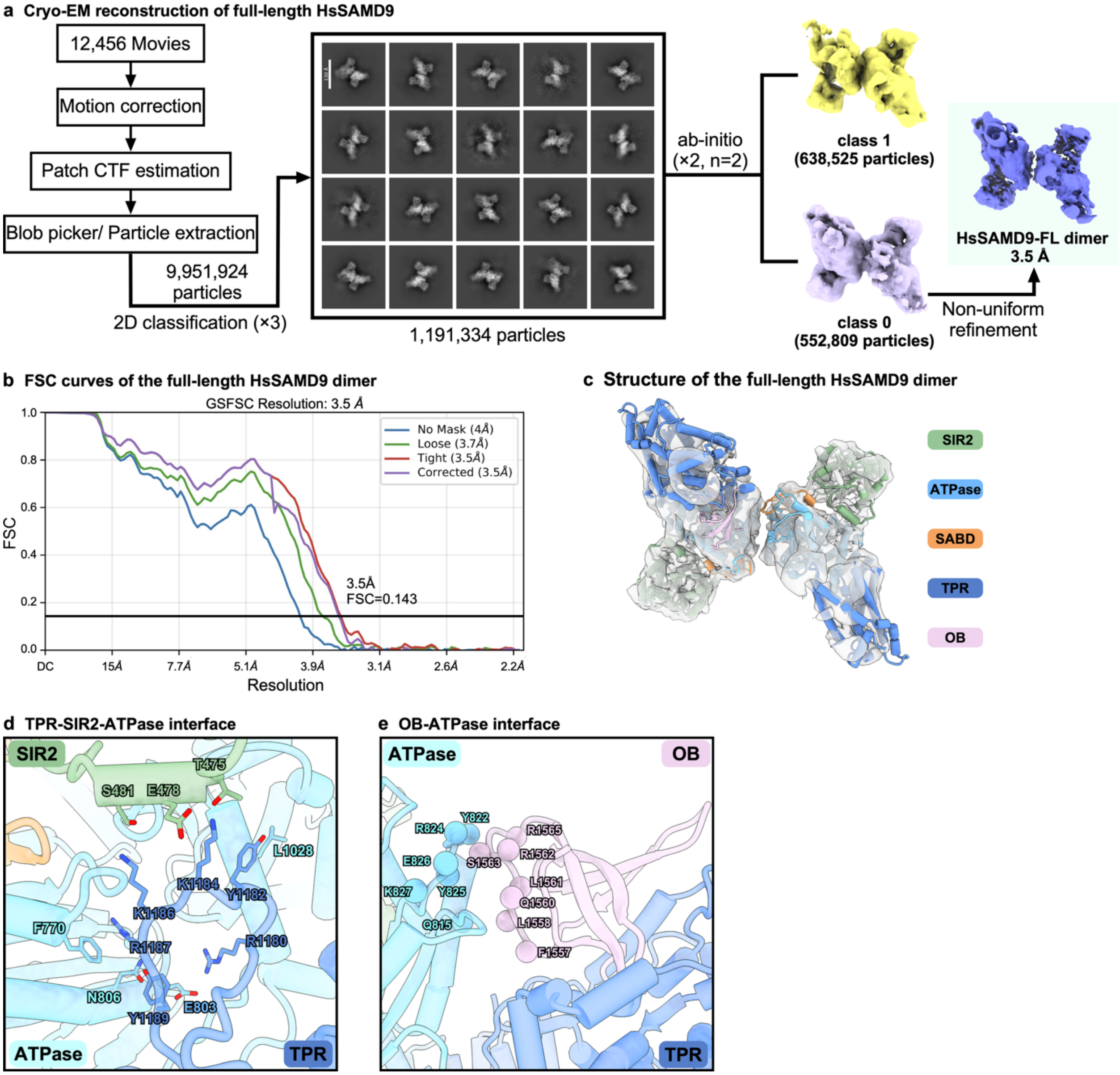



**Extended Data Fig. 3 Cryo-EM structure of full-length human SAMD9 reveals the same ATPase-mediated dimeric assembly.**

**(a)** Cryo-EM data processing workflow for full-length HsSAMD9. Representative 2D class averages and the final 3.5 Å reconstruction of the ATPase-mediated dimer are shown.

**(b)** Gold-standard Fourier shell correlation (FSC) curve for the full-length HsSAMD9 dimer, yielding an overall resolution of 3.5 Å.

**(c)** Cryo-EM density and atomic model of the full-length HsSAMD9 dimer. The resolved density corresponds to the compact C-terminal regulatory module comprising the SIR2, SIR2-ATPase Bridging Domain (SABD), ATPase, TPR, and OB domains, whereas the N-terminal SAM and ALBA domains remain conformationally flexible.

**(d, e)** Close-up views of intramolecular regulatory interfaces that stabilize the compact SAMD9 architecture. (d) TPR-SIR2-ATPase interface. (e) OB-ATPase interface. Representative interactions are shown.

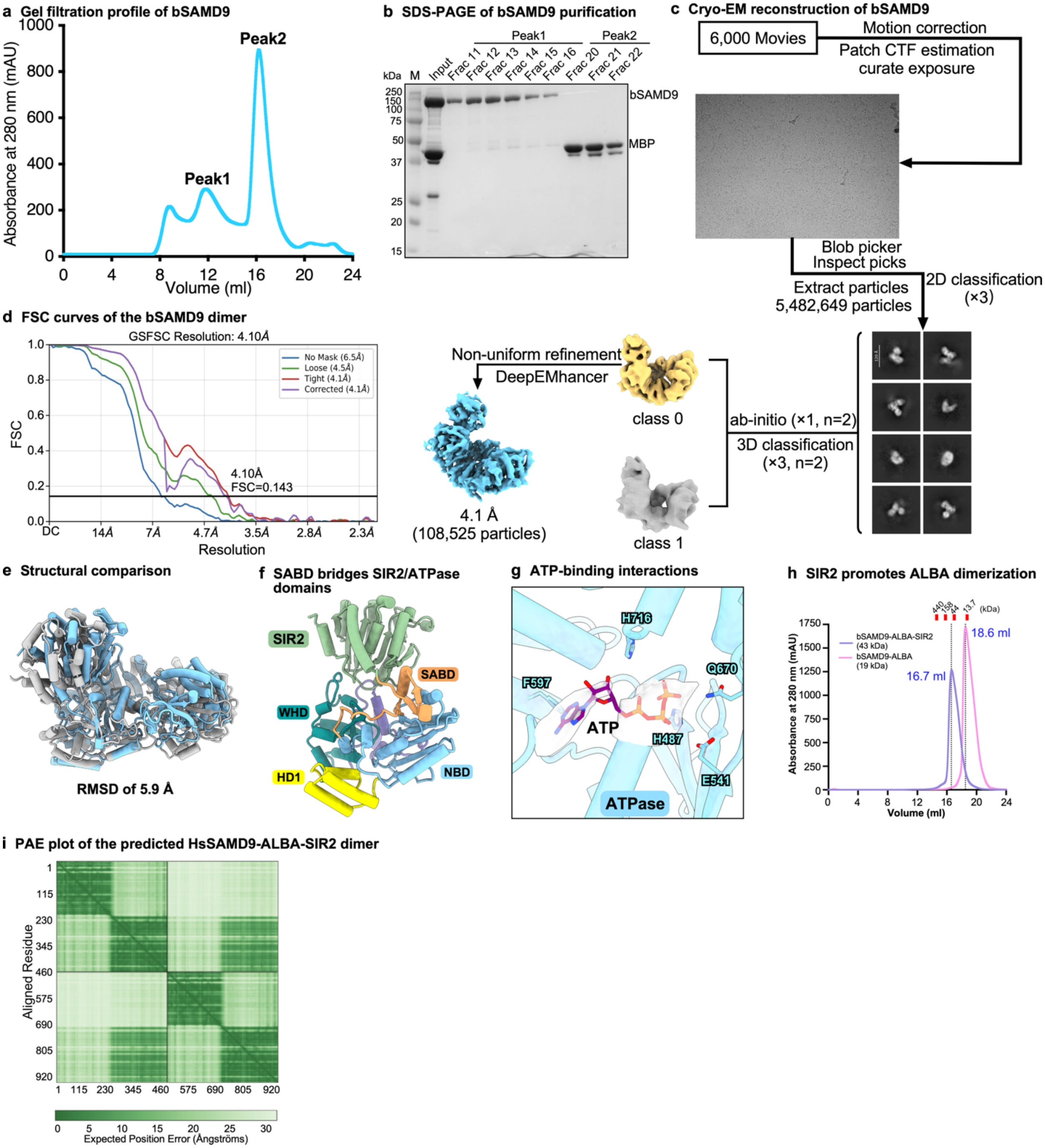


**Extended Data Fig. 4 Structural and biochemical characterization of bacterial SAMD9.**

**(a)** Size-exclusion chromatography profile of purified bSAMD9. Peak 2, corresponding to the predominant oligomeric species, was used for cryo-EM analysis.

**(b)** SDS-PAGE analysis of fractions collected from the size-exclusion chromatography shown in (a).

**(c)** Cryo-EM data processing workflow for bSAMD9. A representative micrograph, 2D class averages, and the final 4.1 Å reconstruction of the SIR2-mediated dimer are shown.

**(d)** Gold-standard Fourier shell correlation (FSC) curve of the bSAMD9 reconstruction, yielding an overall resolution of 4.1 Å.

**(e)** Structural superposition of bacterial and human SAMD9. The overall architectures are highly similar (RMSD = 5.9 Å).

**(f)** Structural organization of the SIR2, SABD, and ATPase domains in bSAMD9, showing SABD bridging the SIR2 and ATPase domains.

**(g)** Close-up view of the ATP-binding pocket of bSAMD9 showing ATP and surrounding residues.

**(h)** Size-exclusion chromatography of purified bSAMD9 ALBA-SIR2 and ALBA constructs. Elution volumes and molecular-mass standards are indicated.

**(i)** PAE plot of the predicted human SAMD9 SIR2-ALBA dimer.

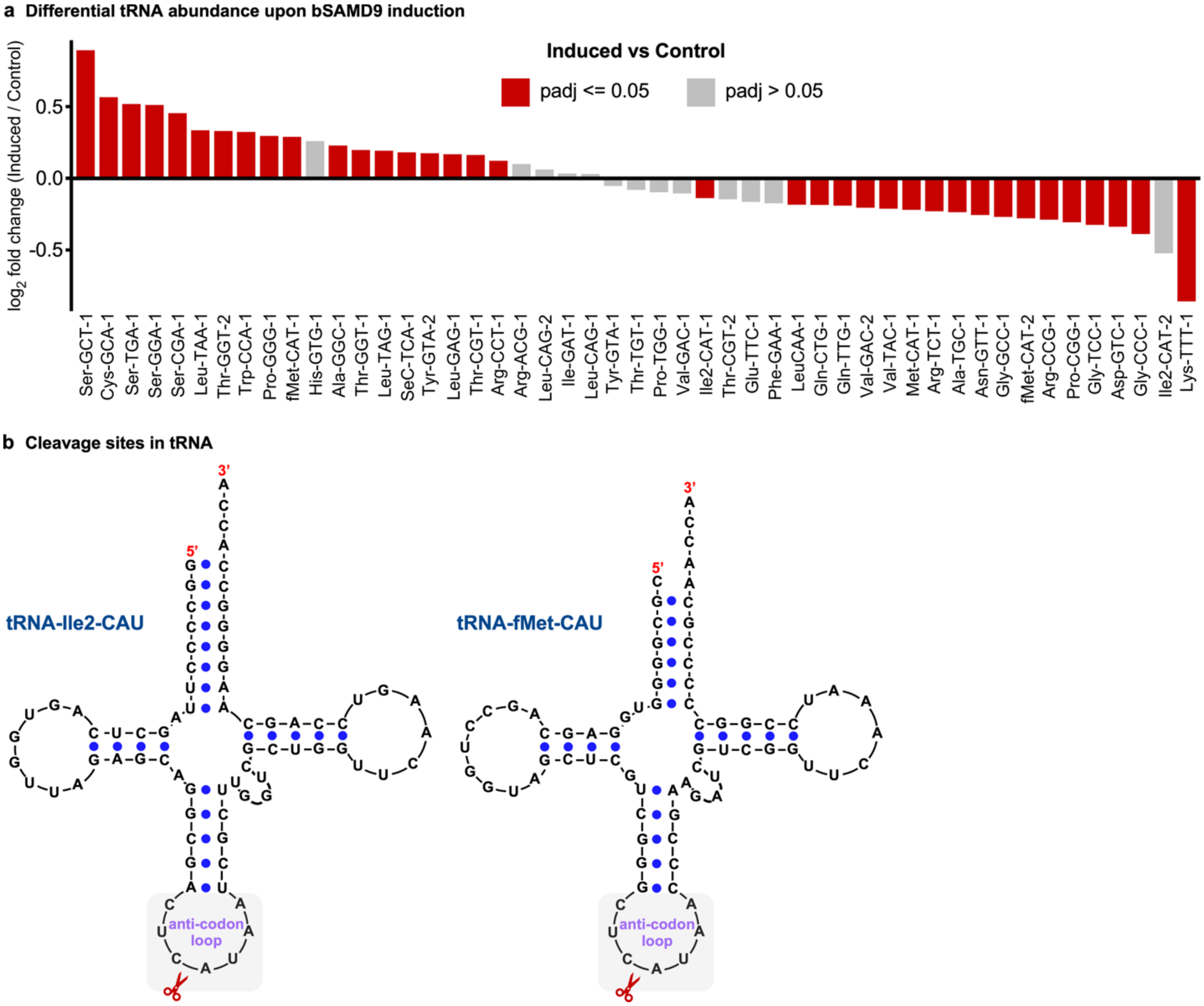


**Extended Data Fig. 5 Global tRNA profiling identifies selective cleavage of initiator methionine and isoleucine tRNAs by bSAMD9.**

**(a)** Differential abundance of individual *E. coli* tRNA isodecoders following induction of bSAMD9. Bars represent $log_2$ fold changes (induced/control). Differentially expressed tRNAs with an adjusted P value (padj) ⩽ 0.05 are shown in red, whereas non-significant changes (padj > 0.05) are shown in gray.

**(b)** Predicted secondary structures of *E. coli* $tRNA^{Ile(CAU)}$ and $tRNA^{fMet(CAU)}$. The cleavage site identified by tRNA-seq and validated by *in vitro* cleavage assays maps to nucleotide 34 within the anticodon loop (red scissors).

### Extended Data Table 1. Cryo-EM data collection, refinement, and validation statistics

| **Data collection and processing** | HsSAMD9ΔSAM monomer<br>EMD-77559<br>PDB 36GX | HsSAMD9ΔSAM dimer<br>EMD-77558<br>PDB 36GW | HsSAMD9 dimer<br>EMD-78060 | bSAMD9 dimer<br>EMD-77194<br>PDB 35UO |
|---|---|---|---|---|
| Magnification | 81,000 | 81,000 | 81,000 | 81,000 |
| Voltage (keV) | 300 | 300 | 300 | 300 |
| Electron exposure (e-/$Å^2$) | 50.00 | 50.00 | 50.00 | 50.00 |
| Defocus range (μM) | 0.8-1.8 | 0.8-1.8 | 0.8-1.8 | 0.5-2.0 |
| Pixel size (Å) | 1.07 | 1.07 | 1.07 | 1.1 |
| Symmetry imposed | C1 | C1 | C1 | C1 |
| Micrographs (no.) | 5523 | 5523 | 12,456 | 6,000 |
| Total particles (no.) | 2,929,795 | 2,929,795 | 9,951,924 | 5,482,649 |
| Final particles (no.) | 905,709 | 602,435 | 552,809 | 108,525 |
| Map resolution (Å) | 3.17 | 3.14 | 3.51 | 4.10 |
| FSC threshold | 0.143 | 0.143 | 0.143 | 0.143 |
| **Refinement** | | | | |
| Initial model | Alphafold3 | Alphafold3 | | Alphafold3 |
| Map Sharpening B factor (Å) | -137.5 | -156.2 | | -159.2 |
| Model composition | | | | |
| Non-H atoms | 9255 | 16650 | | 8887 |
| Protein residues | 1151 | 2036 | | 1252 |
| Ligands | 1 | 4 | | 1 |
| *B* factor ($Å^2$) | | | | |
| Protein | 69.19 | 92.03 | | 138.21 |
| Nucleotide | --- | --- | | --- |
| Ligand | 53.21 | 51.92 | | 112.77 |
| R. m. s deviations | | | | |
| Bond lengths (Å) | 0.003 | 0.002 | | 0.002 |
| Bond angles (°) | 0.600 | 0.533 | | 0.506 |
| Validation | | | | |
| MolProbidty score | 1.91 | 1.77 | | 1.72 |
| Clashscore | 9.16 | 9.99 | | 6.92 |
| Poor rotamers (%) | 0.1 | 0.05 | | 0.0 |
| Ramachandran plot | | | | |
| Favored (%) | 93.50 | 96.33 | | 95.11 |
| Allowed (%) | 6.50 | 3.67 | | 4.81 |
| Disallowed (%) | 0.00 | 0.00 | | 0.00 |
